# pyMut: a Python toolkit for integrated somatic mutation analysis of VCF and MAF data in cancer genomics

**DOI:** 10.64898/2026.12.10.772889

**Authors:** Alba López de Uralde Grande, Jesús Cuesta Bartolomé, Salvador Gomez Martinez, Alejandro Lana Mediavilla, Jaime Álvarez-Benayas, Víctor Javier Sánchez-Arévalo Lobo

## Abstract

**Background:** Somatic mutation analysis in cancer genomics is fragmented across tools that support a single file format and offer limited visualization options. This fragmentation particularly limits researchers working in Python-centric environments, where no actively maintained solution matches the breadth of R-based workflows such as Maftools.

**Results:** We developed pyMut, a modular Python toolkit for integrated analysis of Variant Call Format (VCF) and Mutation Annotation Format (MAF) data. pyMut implements a unified data model, Apache Parquet-based caching, and analytical methods including tumor mutational burden (TMB) estimation, non-negative matrix factorization (NMF)-based mutational signature decomposition with COSMIC v3.4 comparison, Pfam-A protein domain enrichment, automated Variant Effect Predictor (VEP) annotation, and clinical actionability assessment via the OncoKB API. Benchmarking on TCGA acute myeloid leukemia (LAML) and pancreatic adenocarcinoma (PAAD) cohorts shows perfect numerical concordance with Maftools for TMB estimates (Pearson r = 1.000 in both cohorts), concordant mutational signature assignments, and recapitulation of established driver gene patterns and domain-level hotspots.

**Conclusions:** pyMut reproduces established R-based analyses within a Python-native workflow, unifying VCF and MAF support with publication-ready visualizations. It lowers the barrier to reproducible somatic mutation analysis for researchers who rely on Python.

## BACKGROUND

Next-generation sequencing (NGS) has transformed cancer genomics by enabling the systematic characterization of somatic single-nucleotide variants (SNVs), insertions and deletions across large patient cohorts [1]. Public resources such as The Cancer Genome Atlas (TCGA) have accelerated the discovery of driver genes, biomarkers and mutational processes, but the scale and complexity of sequencing data now challenge routine analysis and interpretation.

Most software tools address only a subset of the somatic mutation workflow. In R, Maftools provides a comprehensive framework for analyzing and visualizing MAF files [2], and packages such as MutationalPatterns, musicatk and sigflow offer in-depth mutational signature analysis within the same ecosystem [3–5]. VIVA and VCFtools focus on Variant Call Format (VCF) processing or basic filtering [6,7]. In Python, libraries such as fuc offer useful file-conversion utilities but do not cover cancer-specific analysis or visualization [8]; dedicated signature packages such as SigProfilerExtractor and MuSiCal cover signature extraction and fitting but not the broader, Maftools-equivalent workflow [9,10]; and MutScape provides mutational signature analysis and multi-track cohort visualization but lacks a unified VCF/MAF data model and the breadth of annotation, filtering and analytical methods available in Maftools [11]. Researchers therefore combine multiple tools, convert files manually between VCF and MAF, and maintain parallel pipelines in different programming languages.

This fragmentation weighs most heavily on groups that work in Python-centric data science and machine-learning environments. Modern analysis pipelines, notebook environments and deep-learning frameworks are built in Python, yet no actively maintained, Python-native toolkit combines analytical coverage comparable to Maftools with publication-ready visualizations. The result is duplicated effort, error-prone format conversions and workflows that are hard to share across research groups.

We developed pyMut to fill this gap. pyMut analyzes somatic mutations from both VCF and MAF files through a unified PyMutation object that standardizes variant information, sample metadata and analysis state, enabling seamless transitions between preprocessing, annotation, filtering, statistical analysis and visualization. The toolkit implements Apache Parquet-based caching, automated annotation via Ensembl Variant Effect Predictor (VEP) [12], tumor mutational burden (TMB) calculation [13], COSMIC-aligned mutational signature decomposition [14–16], Pfam-A protein domain enrichment [17] and clinical actionability assessment through OncoKB [18], together with visualization functions that reproduce core Maftools capabilities natively in Python.

We asked two questions of the software. First, does pyMut reproduce Maftools reference analyses with numerical fidelity? Second, does it recover known cancer biology end-to-end, from raw mutation files to publication-ready figures? Using the TCGA acute myeloid leukemia (LAML) [19] and pancreatic adenocarcinoma (PAAD) [20] cohorts, we show that the answer to both is yes.

## IMPLEMENTATION

### Architecture and implementation overview

We implemented pyMut in Python (>= 3.10) as five modules - input/output operations, variant annotation, filtering, analytical methods, and data export/combination - all operating on a shared PyMutation object. The object stores variants in a VCF-like table, file provenance and transformation history in a metadata container, and the active sample list for cohort-level analyses (Figure 1B). The code relies on pandas (v2.3.3), NumPy (v1.26.4) [21], scikit-learn (v1.7.2) [22], SciPy (v1.11.4) [23] and PyArrow (v14.0.2); all figures are generated with matplotlib (v3.10.9) [24].

**Figure 1.**
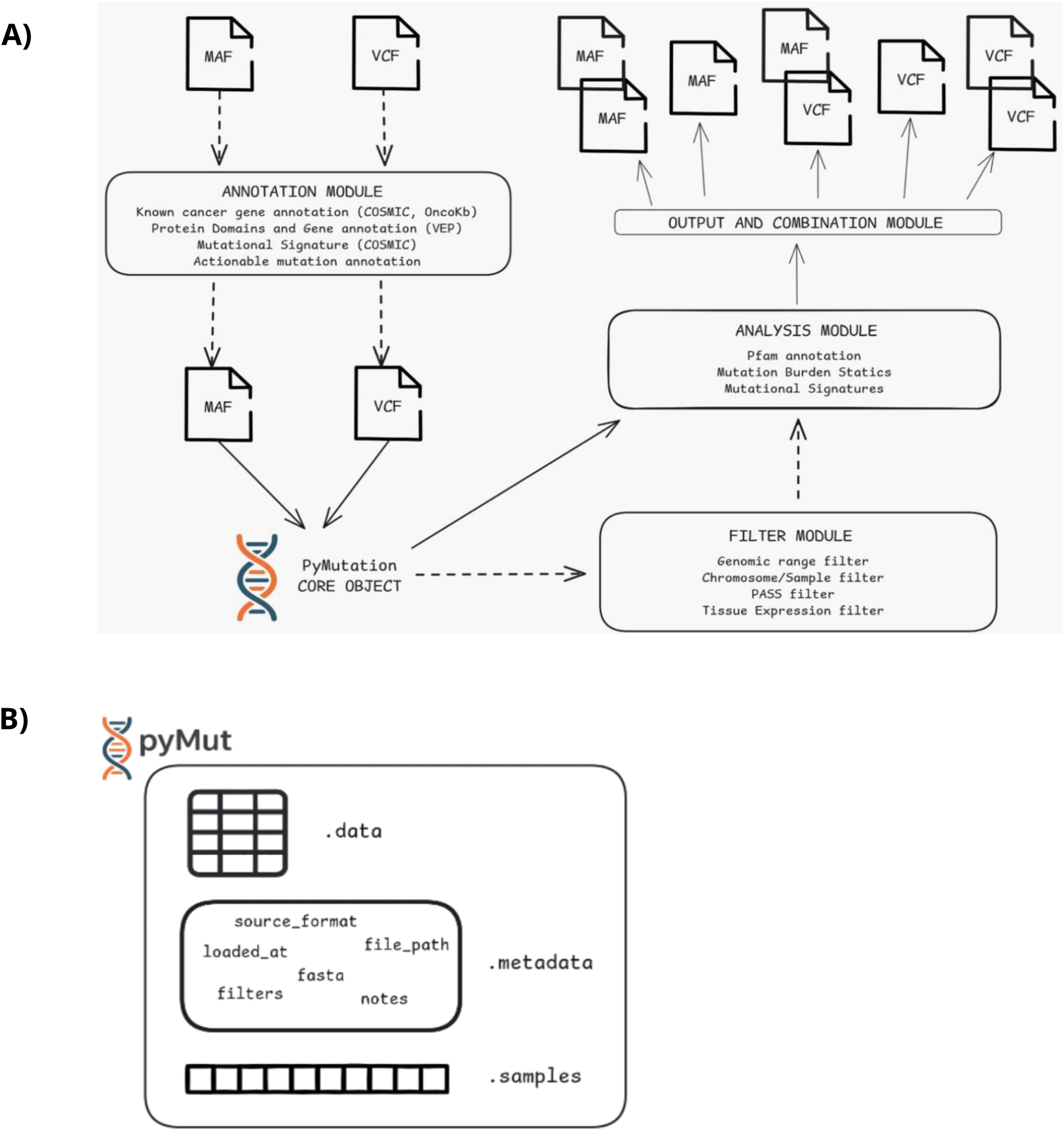
pyMut architecture and the unified PyMutation data model. (A) Modular architecture of pyMut. MAF and VCF input files are parsed into a shared PyMutation core object. The annotation module adds known cancer gene annotation (COSMIC, OncoKB), protein-domain and gene annotation (VEP), mutational signatures (COSMIC) and actionable-mutation annotation. The filter module provides genomic-range, chromosome/sample, VCF PASS and tissue-expression filters. The analysis module computes Pfam annotation, mutation burden statistics and mutational signatures. The output and combination module exports and merges MAF and VCF files. Dashed arrows indicate data flow into the core object. (B) Structure of the PyMutation object: .data, the variant table; .metadata, a container recording source_format, file_path, loaded_at, fasta, filters and notes (full transformation history); and .samples, the active sample list used for cohort-level analyses. MAF, Mutation Annotation Format; VCF, Variant Call Format; VEP, Variant Effect Predictor.

### Data model and caching

The input module parses VCF v4.x [7] and MAF [25] files, including compressed inputs, into the PyMutation schema for both GRCh37 and GRCh38 [26]. The VCF parser decodes INFO annotations, expands multi-sample genotypes and derives MAF-compatible fields (Hugo_Symbol, Variant_Type, Variant_Classification); the MAF parser maps long-format tables onto the same schema. For each processed file, an MD5 hash of path, size and modification time keys a Parquet-serialized cache; subsequent runs load the cached object unless the source file changes.

### Variant annotation

The annotation module wraps Ensembl VEP (v114) for offline use with both formats [12]. For MAF inputs, genomic region keys were constructed from chromosome, start and end coordinates, reference allele, and alternate allele. These keys were used to merge the VEP results back into the MAF-derived table. Cancer gene context was added by cross-referencing the COSMIC Cancer Gene Census (v102) [27] and OncoKB [18].

Pfam-A domain assignment supports two strategies: a basic mode, matching variants by gene symbol and protein position against a maftools-equivalent domain table, and an extended mode, which additionally matches by UniProt accession and protein position against an embedded DuckDB database of Pfam-UniProt mappings (taking precedence when both resolve a variant), with fallback to explicit VEP domain fields and then text parsing for any variant still unmapped [17]. Clinical actionability was assessed through the OncoKB public API (v1/annotate/mutations/byGenomicChange) in rate-limited batches.

### Filtering

Filters were applied by genomic region (chromosome, interval, gene set), sample set, VCF FILTER status (PASS only) and tissue-specific expression using Human Protein Atlas RNA consensus data (rna_cancer_consensus.json) [28]. For the PAAD analyses, we required medium or high expression in pancreatic tissue. Every filter logged its criteria and the number of retained variants to the object metadata.

### Analytical methods

TMB was computed as non-synonymous mutations per megabase from the Variant_Classification field, with user-defined capture size [13]. Mutational signatures followed the COSMIC framework [14]: we built 96-channel trinucleotide context matrices from a reference FASTA [26], factorized them with NMF [15] across a range of ranks, selected the optimal rank by reconstruction error and stability (other frameworks avoid rank pre-specification altogether [29]), and matched extracted profiles to COSMIC SBS96 v3.4 [27] by cosine similarity. Domain enrichment aggregated variant burden per Pfam-A domain or per amino-acid position [17].

### Validation and benchmarking

We assessed correctness with unit tests, golden tests against reference Parquet outputs, and round-trip input/output tests. For external validation, we ran pyMut and Maftools [2] on identical TCGA inputs with matched parameters and compared filtering outputs (Jaccard similarity), per-sample TMB (Pearson correlation) and mutational signatures (COSMIC assignment and cosine similarity). We additionally inspected MutScape [11] example datasets and outputs as an external reference for visualization conventions. Benchmarking measured load time and peak memory with and without caching on synthetic VCF files (2,000 and 50,000 variants) and a MAF file (2,000 records).

### Datasets

Analyses used publicly available TCGA LAML [19] and PAAD [20] cohorts from the TCGA Pan-Cancer project [30], 1000 Genomes Project Phase 3 VCFs [31], Ensembl reference genomes (GRCh37/GRCh38) [26], VEP cache v114 [12], COSMIC v102 and SBS96 v3.4 [27], Pfam-A annotations [17] and Human Protein Atlas expression consensus data [28].

## RESULTS

### pyMut architecture and unified data model

pyMut comprises five interconnected modules: input/output, variant annotation, filtering, analytical methods, and data export/combination, that all operate on a shared PyMutation object (**Figure 1A**). This object standardizes heterogeneous VCF and MAF inputs into a single representation while preserving provenance, it stores a VCF-like variant table, a metadata container recording file origin, genome assembly and the complete transformation history, and a dynamic list of active samples for cohort-level analyses (**Figure 1B**).

Round-trip tests confirmed that this representation is lossless. Converting VCF→PyMutation→VCF and MAF→PyMutation→MAF preserved 100% of variant calls, genotypes and annotation fields in every test file, from a 1,000-variant single-chromosome VCF to the full TCGA LAML and PAAD MAF cohorts, with zero missing records, zero spurious records and zero genotype mismatches **(Figure S1)**. The unified model therefore carries variant content through the analysis layer without alteration, regardless of input format or cohort size.

In summary, the PyMutation object unifies VCF and MAF data without information loss, round-trip conversion was exact in all four test datasets. pyMut can thus act as an intermediate analysis layer that leaves variant content untouched, which is the precondition for the benchmarking that follows.

### Parquet-based caching speeds up iterative analysis

On first use, pyMut parses each input file into a PyMutation object and serializes it to a compressed Parquet file. The cache path is derived from an MD5 hash of the input path, file size, modification time, and relevant processing parameters. On subsequent runs, pyMut reloads the cached table and reconstructs the PyMutation object when the same cache key is found. Changes in the input file size or modification time generate a different cache key and therefore trigger reprocessing.

Caching cut read times by 43- to 112-fold for VCF files and 12-fold for a MAF file (**Figure 2A**) and reduced peak memory by 1.6- to 4.4-fold across all test files (**Figure 2B**). Gains grew with file size: for the 50,000-variant VCF, load time fell from 174.08 s to 1.56 s and peak memory from 3,561 MB to 814 MB. Because caching is transparent to the user, these speedups apply directly to iterative workflows in which the same cohort is filtered, re-annotated or re-plotted many times.

**Figure 2.**
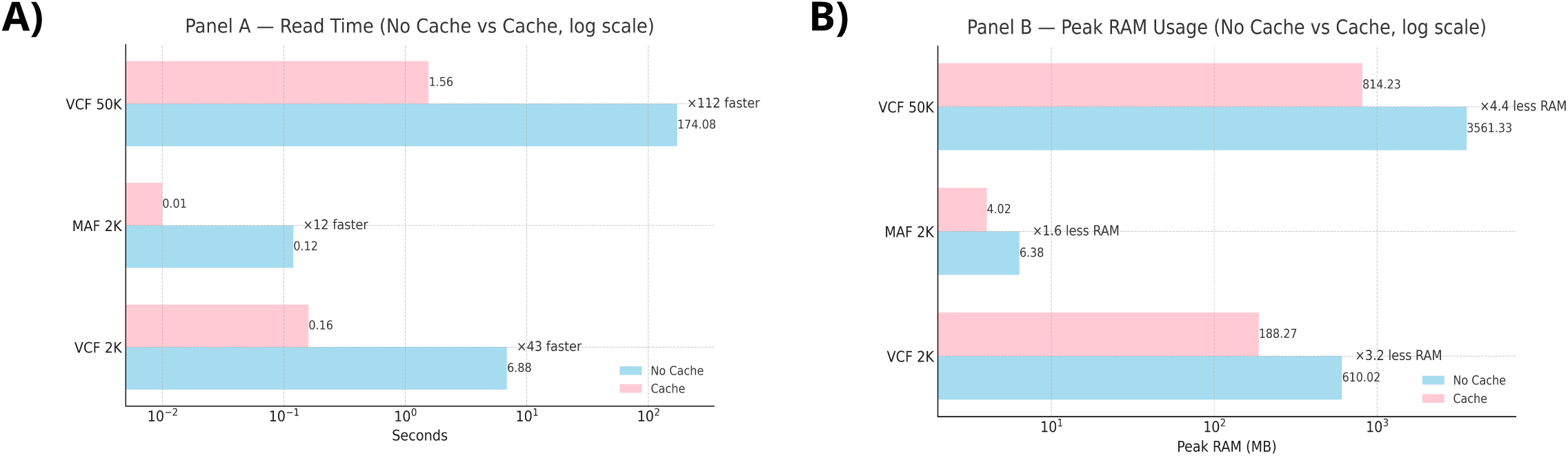
Parquet-based caching accelerates iterative loading and reduces memory use. (A) Read time (seconds, log scale) with (Cache) and without (No Cache) Parquet caching for three test files: a 2,000-variant VCF (6.88 s uncached vs 0.16 s cached; 43-fold faster), a 2,000-record MAF (0.12 s vs 0.01 s; 12-fold) and a 50,000-variant VCF (174.08 s vs 1.56 s; 112-fold). (B) Peak RAM usage (MB, log scale) for the same files: VCF 2K, 610.02 MB vs 188.27 MB (3.2-fold less RAM); MAF 2K, 6.38 MB vs 4.02 MB (1.6-fold); VCF 50K, 3,561.33 MB vs 814.23 MB (4.4-fold). Caching is keyed by an MD5 hash of file path, size and modification time, and invalidates automatically when the source file changes.

In summary, Parquet caching removes the repeated-parsing bottleneck of exploratory analysis, with the largest benefit, two orders of magnitude faster loading, on the largest file. Performance scales with input size, so caching matters most exactly where it is most needed.

### Comprehensive variant annotation

We applied the annotation module to the TCGA LAML and PAAD cohorts. For MAF inputs, pyMut converted genomic coordinates to Ensembl VEP’s region format before running VEP through its wrappers, and for VCF inputs the file was passed directly to VEP. Results were reintegrated into the variant table, adding up to 22 functional fields per variant, including gene symbols, transcript/feature identifiers, protein-level effects, and UniProt domain annotations, alongside the original genomic position, for both MAF and VCF inputs **(Figure S2)**. Annotated objects can be written back to MAF or to VCF files with the new fields encoded in a dedicated INFO subfield, so annotated results remain interoperable with external tools. Cross-referencing against the COSMIC Cancer Gene Census (v102) and OncoKB added oncogene/tumor-suppressor status, COSMIC tier and membership in clinical sequencing panels. In TCGA PAAD, a three-tier Pfam-A lookup (embedded DuckDB database, explicit VEP domain fields, fallback text parsing) assigned half of all variants (50.0%) to functional domains, and OncoKB API annotation stratified variants by therapeutic evidence level in both cohorts.

In summary, a single command chain takes raw VCF or MAF files to fully annotated, exportable variant tables enriched with functional, cancer-gene, domain and clinical-actionability context. The annotation layer covers the same ground as the reference R workflow while remaining Python-native and interoperable.

### Flexible filtering with full traceability

The filtering module supports genomic-region, gene, sample, quality (VCF PASS) and tissue-specific expression filters, applied alone or in combination, and every filter logs its criteria and the number of retained variants to the object metadata, making each transformation auditable. Applied to TCGA PAAD with a threshold of medium or high pancreatic expression [28], the tissue-specific filter retained 30,634 mutations (69.3%) in genes with documented pancreatic expression and excluded 13,561 mutations (30.7%) in genes with low or no pancreatic expression **(Figure S3A)**.

In summary, filters behave as designed on real data: quality filtering removed low-confidence calls, and expression filtering preferentially removed mutations in genes not expressed in the relevant tissue. The logged, auditable filter history makes filtered cohorts fully reproducible.

### pyMut reproduces Maftools analyses with numerical fidelity

We compared pyMut with Maftools on identical TCGA inputs with matched parameters. Both tools produced identical results. Filtering to chromosomes 1, 2, 3, and 17 retained 624 variants in TCGA LAML and 12,839 in TCGA PAAD; filtering to the *DNMT3A* locus in LAML (chr2:25,455,845-25,565,459) and the TP53 locus in PAAD (chr17:7,571,720–7,590,868) retained 54 and 119 variants, respectively **(Figure S3B, S3C)**. Across all comparisons, every record was shared, with no tool-specific calls (Jaccard similarity = 1.0 in the four filters) **(Figure S3D)**. We evaluated whether both tools gave identical TMB estimates. At the per-sample level, values fell on the identity line (Pearson r = 1.000) in LAML and PAAD (**Figure 3**); at the cohort level, the distributions matched.

**Figure 3.**
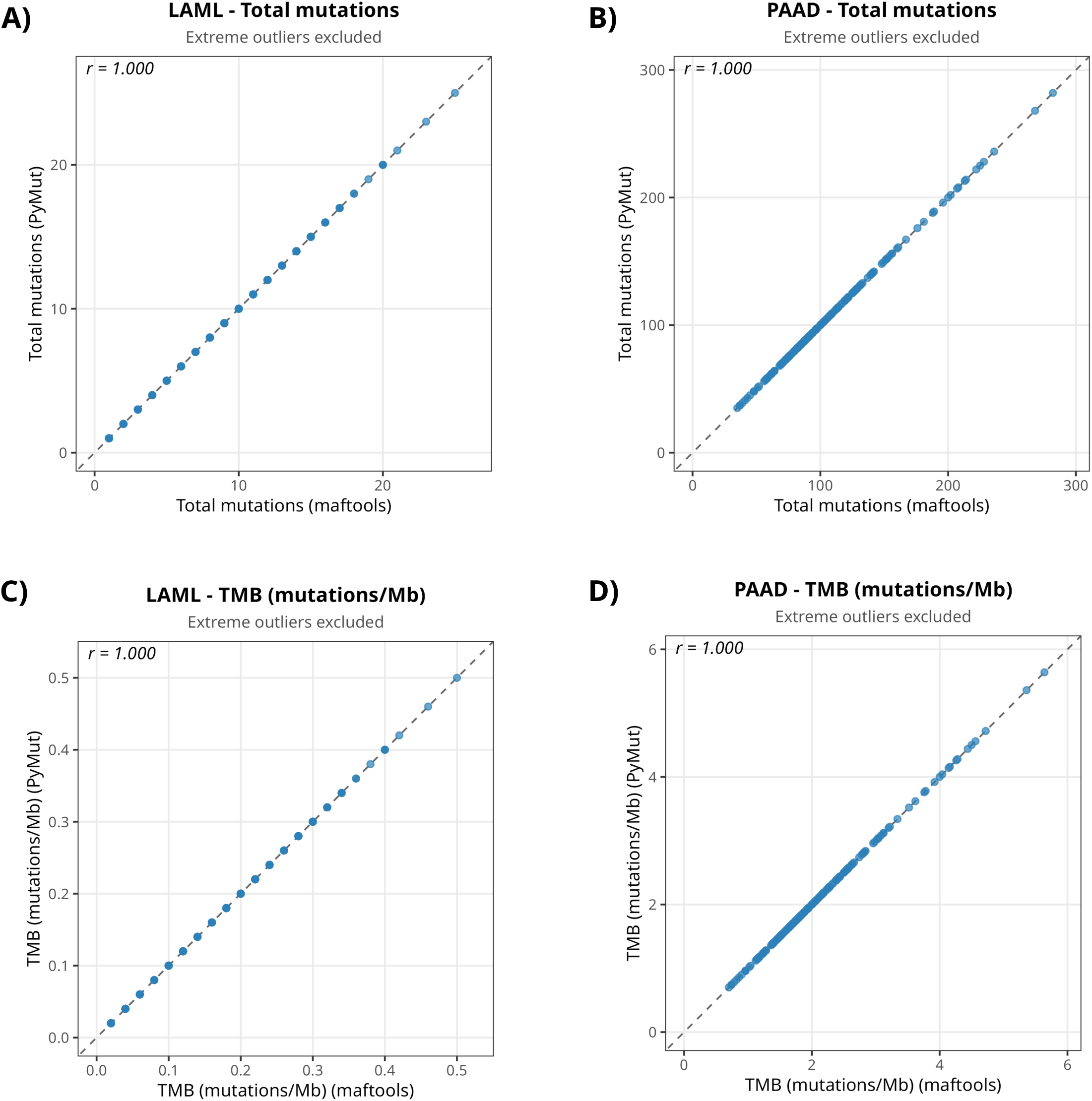
pyMut reproduces Maftools total mutation counts and TMB estimates exactly. Per-sample scatter plots of pyMut versus Maftools values for TCGA cohorts, with the identity line (dashed): (A) total mutations in LAML; (B) total mutations in PAAD; (C) tumor mutational burden (TMB, mutations/Mb) in LAML; (D) TMB in PAAD. Extreme outliers were excluded from all four panels. All points lie on the identity line (Pearson r = 1.000 in every panel). TMB was computed as non-synonymous mutations per megabase.

Mutational signatures also matched between tools. Both tools extracted three signatures from LAML and assigned the same COSMIC references (**Figure 4**). Two signatures matched their references closely (SBS1, cosine similarity 0.86; SBS3, 0.83), whereas the third matched SBS6 moderately (cosine similarity 0.54 in both implementations). We therefore treat the SBS6-like signature as partial evidence of mismatch-repair deficiency, not a definitive assignment.

**Figure 4.**
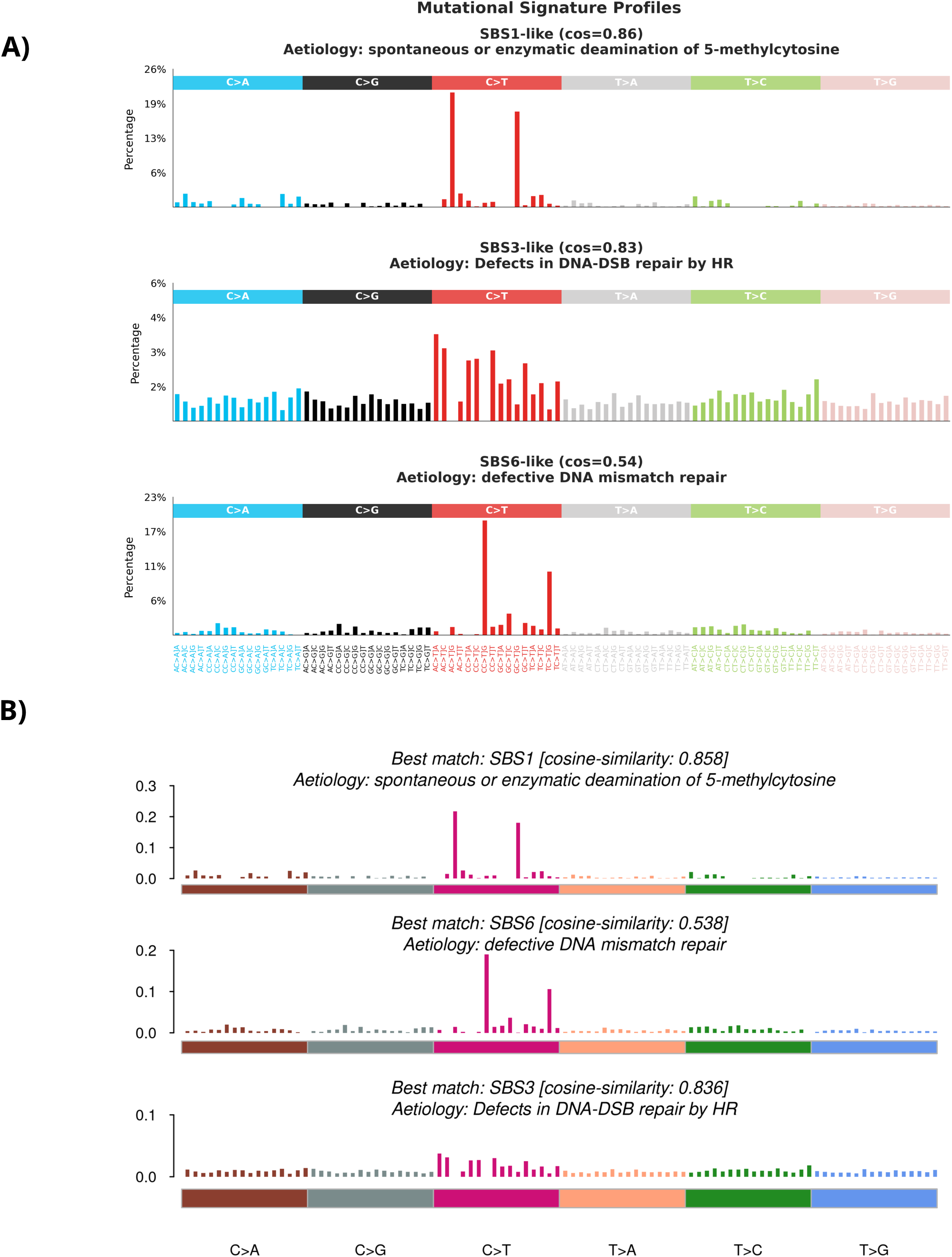
Mutational signature extraction in TCGA LAML is concordant between pyMut and Maftools. 96-channel trinucleotide-context profiles of the three signatures extracted by non-negative matrix factorization, grouped by substitution class (C>A, C>G, C>T, T>A, T>C, T>G), with the closest COSMIC SBS96 v3.4 reference match, its cosine similarity (cos) and the COSMIC-annotated aetiology. (A) Signatures extracted by pyMut: SBS1-like (cos = 0.86; spontaneous or enzymatic deamination of 5-methylcytosine), SBS3-like (cos = 0.83; defects in DNA double-strand-break repair by homologous recombination) and SBS6-like (cos = 0.54; defective DNA mismatch repair). (B) Signatures extracted by Maftools from the same cohort, with the same best matches: SBS1 (cosine similarity 0.858), SBS6 (0.538) and SBS3 (0.836). Both tools recover the same COSMIC assignments; the SBS6-like signature is only moderately supported (cos ≈ 0.54) in both implementations.

In summary, pyMut reproduces the Maftools reference analyses with numerical fidelity: filters returned identical record sets, TMB correlated perfectly in two cohorts, and signature extraction recovered the same COSMIC assignments, including the same moderately supported SBS6-like profile.

### pyMut recapitulates the mutational landscape of TCGA LAML

We ran pyMut end-to-end on the TCGA LAML cohort (193 tumor samples). The summary plot shows the low mutational burden typical of hematological malignancies, median 9 variants per sample, with a predominance of missense mutations and C>T transitions (**Figure 5A**). Gene-level frequencies matched the driver landscape reported for this cohort [19,32]: *FLT3* ranked first (26.9% of samples), followed by *DNMT3A* (24.9%), *NPM1* (17.1%) and *IDH2* (10.4%) (**Figure 5A, 5B)**, and the waterfall ordering exposed multi-hit samples (**Figure 5B**).

**Figure 5.**
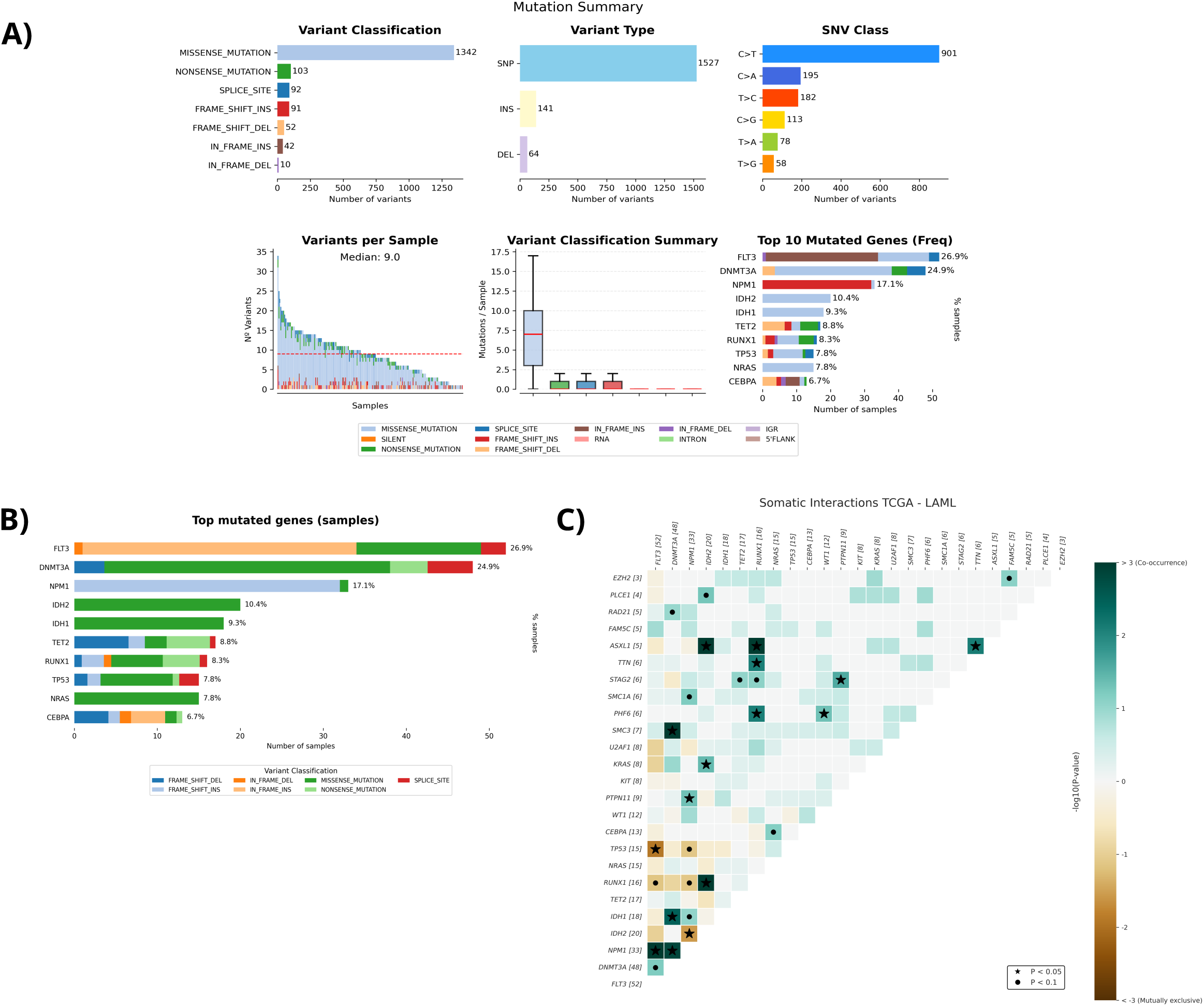
pyMut recapitulates the somatic mutation landscape of TCGA LAML (193 tumor samples). (A) Cohort summary plot. Variant classification: missense 1,342; nonsense 103; splice site 92; frameshift insertion 91; frameshift deletion 52; in-frame insertion 42; in-frame deletion 10. Variant type: SNP 1,527; INS 141; DEL 64. SNV class: C>T 901; C>A 195; T>C 182; C>G 113; T>A 78; T>G 58. Variants per sample: median 9.0 (dashed line). Bottom right: top 10 mutated genes by frequency. (B) Top mutated genes per sample, colored by variant classification: FLT3 26.9%; DNMT3A 24.9%; NPM1 17.1%; IDH2 10.4%; IDH1 9.3%; TET2 8.8%; RUNX1 8.3%; TP53 7.8%; NRAS 7.8%; CEBPA 6.7% (number of mutated samples per gene in brackets on the axis). (C) Somatic-interaction heatmap for the 25 most frequently mutated genes (TCGA LAML). Color encodes −log10(p-value) from Fisher’s exact test: green, co-occurrence; brown, mutual exclusivity. Symbols mark nominal significance: star, p < 0.05; dot, p < 0.1 (p-values unadjusted; after FDR correction only RUNX1-ASXL1, IDH2-RUNX1 and IDH2-ASXL1 remain significant, FDR = 0.040). SNP, single-nucleotide polymorphism; INS, insertion; DEL, deletion; FDR, false discovery rate.

The somatic interaction heatmap recovered the expected genetic architecture (**Figure 5C**). *NPM1* and *FLT3* alterations showed a trend toward co-occurrence (OR = 3.79; nominal p = 0.001) and *NPM1* and *TP53* alterations showed no overlap (OR = 0; nominal p = 0.079), but neither pair remained statistically significant after false discovery rate (FDR) correction (FDR = 0.063 and 0.955). Three co-occurrence pairs did remain significant after correction (FDR = 0.040): *RUNX1-ASXL1* (OR = 58.67), *IDH2-RUNX1* (OR = 9.81) and *IDH2-ASXL1* (OR = 43.00), all previously described as cooperative in AML **(Supplementary Table S1)**.

In summary, without any tool-specific tuning, pyMut recovered the known LAML landscape, low burden, C>T dominance, and the FLT3/DNMT3A/NPM1 driver hierarchy, and reproduced the cohort’s cooperative mutation structure, although only the strongest interaction pairs survived multiple-testing correction at this cohort size.

### pyMut recapitulates the mutational landscape of TCGA PAAD

In the TCGA PAAD cohort (184 tumor samples), the oncoplot reproduced the canonical driver hierarchy of pancreatic adenocarcinoma (**Figure 6A**). *KRAS* was mutated in 75.5% of samples and *TP53* in 64.1%, followed by *TTN* and *CDKN2A*; 178 of 184 samples (96.7%) carried at least one alteration in the displayed genes. One sample appeared as an extreme TMB outlier (∼14,938 mutations/Mb) on the TMB track and was excluded from distribution analyses. Cross-cohort comparison positioned PAAD among the low-TMB malignancies, with a small subset of samples above 10 mutations/Mb (**Figure 6B**).

**Figure 6.**
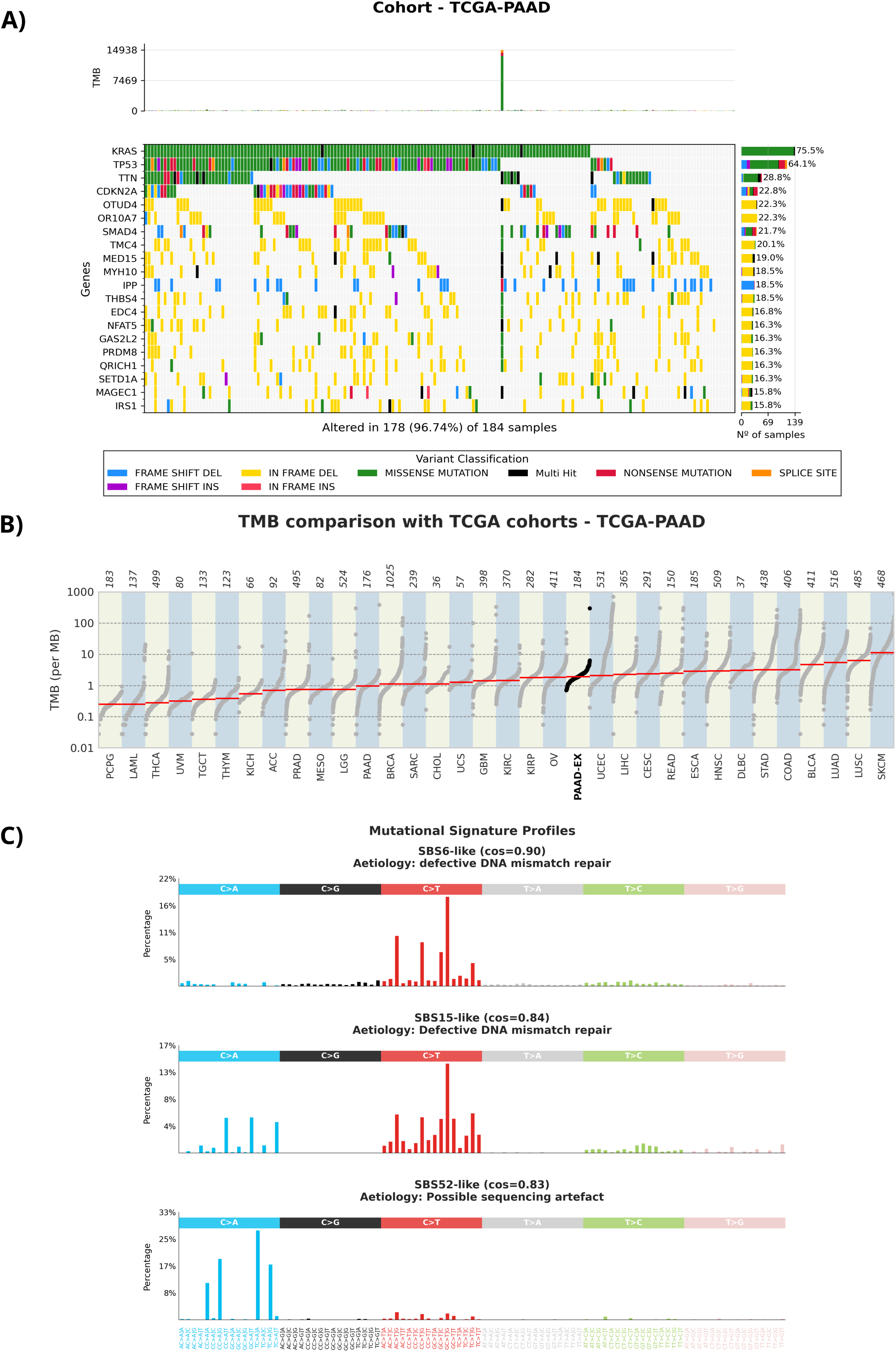
pyMut recapitulates the somatic mutation landscape of TCGA PAAD (184 tumor samples). (A) Oncoplot of the top 20 mutated genes, with a per-sample TMB track (top) and variant classification color-coded as indicated. KRAS is mutated in 75.5% of samples and TP53 in 64.1%, followed by TTN (28.8%) and CDKN2A (22.8%); 178 of 184 samples (96.74%) carry at least one alteration in the displayed genes. One sample with an extreme TMB (∼14,938 mutations/Mb, top track) was excluded from distribution analyses. (B) TMB (mutations/Mb, log scale) of the PAAD cohort (PAAD-EX, highlighted) compared with 36 TCGA Pan-Cancer cohorts; grey points are individual samples and red segments mark cohort medians. PAAD ranks among the low-TMB malignancies, with a small subset of samples above 10 mutations/Mb. (C) 96-channel mutational signature profiles of the three signatures extracted from the cohort, with closest COSMIC SBS96 v3.4 match and cosine similarity: SBS6-like (cos = 0.90; defective DNA mismatch repair), SBS15-like (cos = 0.84; defective DNA mismatch repair) and SBS52-like (cos = 0.83; possible sequencing artefact, reported as a computational match only). TMB, tumor mutational burden.

Signature decomposition resolved three dominant processes (**Figure 6C**). Two profiles matched mismatch-repair-associated references closely (SBS6, cosine similarity 0.90; SBS15, 0.84). The third matched SBS52 (cosine similarity 0.83), which COSMIC annotates as a possible sequencing artefact [27,33]; we therefore report it as a computational match, not a validated biological process. The three-signature composition differs from the LAML profile, showing that the same pipeline resolves distinct, cancer-type-specific signatures across cohorts.

In summary, pyMut recovered the established PAAD driver hierarchy (*KRAS*, *TP53*), placed the cohort correctly among low-TMB cancers, and decomposed its mutational spectra into two mismatch-repair-associated signatures plus a third profile flagged as a possible artefact, an assignment we report with the appropriate caution.

### Domain-level patterns match known protein biology

Lollipop plots placed recurrent mutations within protein domains (**Figure 7**). In LAML, DNMT3A alterations (24.9% of samples) concentrated at the R882 hotspot in the C-terminal DNA methyltransferase domain, with missense mutations predominating (**Figure 7A**). In PAAD, TP53 alterations (64.1% of samples) clustered in the DNA-binding domain around the labelled R175H hotspot, with additional density toward the P53_tetramer region (**Figure 7B**). For both genes, the pyMut plots (top panels) displayed mutation sets identical to the corresponding Maftools plots (bottom panels).

**Figure 7.**
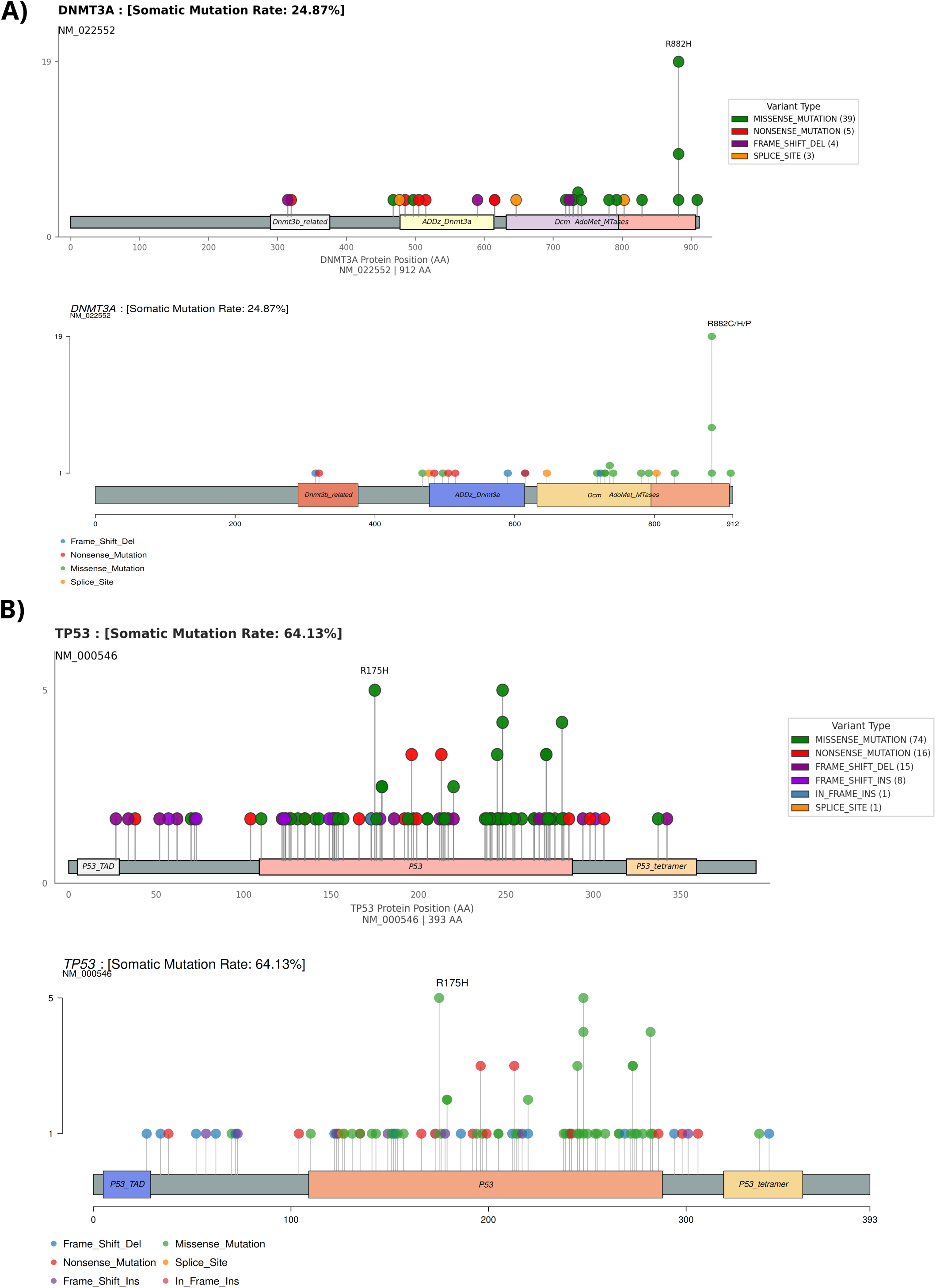
Protein-level mutation patterns in DNMT3A (LAML) and TP53 (PAAD) are identical between pyMut and Maftools. Lollipop plots of somatic mutations along the protein; for each gene the pyMut output (top) is shown above the corresponding Maftools plot (bottom), with Pfam domains indicated below the protein axis. (A) DNMT3A in TCGA LAML (transcript NM_022552, 912 aa; somatic mutation rate 24.87%). pyMut panel: 51 variants (39 missense, 5 nonsense, 4 frameshift deletions, 3 splice site). Mutations concentrate at the R882H hotspot (19 samples) in the C-terminal Dcm_AdoMet_MTases DNA-methyltransferase domain, adjacent to the Dnmt3b_related and ADDz_Dnmt3a regions. The Maftools panel shows the identical mutation set (hotspot labelled R882C/H/P). (B) TP53 in TCGA PAAD (transcript NM_000546, 393 aa; somatic mutation rate 64.13%). pyMut panel: 115 variants (74 missense, 16 nonsense, 15 frameshift deletions, 8 frameshift insertions, 1 in-frame insertion, 1 splice site), concentrated in the P53 DNA-binding domain with a labelled R175H hotspot and flanked by the P53_TAD and P53_tetramer regions; the Maftools panel displays the identical mutation set. aa, amino acids.

In summary, at protein resolution, pyMut reproduced the fine-grained mutational architecture of DNMT3A (R882) and TP53 (R175H) and yielded domain-level representations identical to the reference implementation, extending the cross-tool agreement from cohort statistics down to individual residues.

### Pfam domain enrichment recovers known functional regions

To test whether domain-level aggregation adds information beyond gene frequencies, we quantified variant burden per Pfam-A domain in each cohort using pyMut’s basic annotation strategy so that results would be directly comparable to Maftools. In TCGA PAAD, 17,358 of 34,693 variants (50.0%) mapped to a Pfam-A domain (**Figure 8A**). The top-ranked domains fell into two groups (**Figure 8A-C**). The first contained canonical PDAC driver regions, including the P53 DNA-binding domain (111 variants; 98% from TP53) and the KRAS-containing COG1100 GTPase region (175 variants; 81% from KRAS). The second, larger group reflected long genes and passenger load, for example, the 7tm_1 olfactory-receptor domain (607 variants dispersed across 317 genes) and the transient-receptor-potential channel domain spread across TRPV2, TRPC6, TRPC5 and TRPV6, and position-level analysis confirmed that these passenger-rich domains are highly dispersed across proteins, whereas driver domains are dominated by a single gene (**Figure 8B, 8C)**. As an external check, domain-level counts agreed almost perfectly with Maftools (Pearson r = 1.000 in all four comparisons; exact matches in 4,020 of 4,032 PAAD domains for variants per domain and 4,024 of 4,032 for genes per domain, and 503 of 503 LAML domains for both measures) (**Figure 8D**).

**Figure 8.**
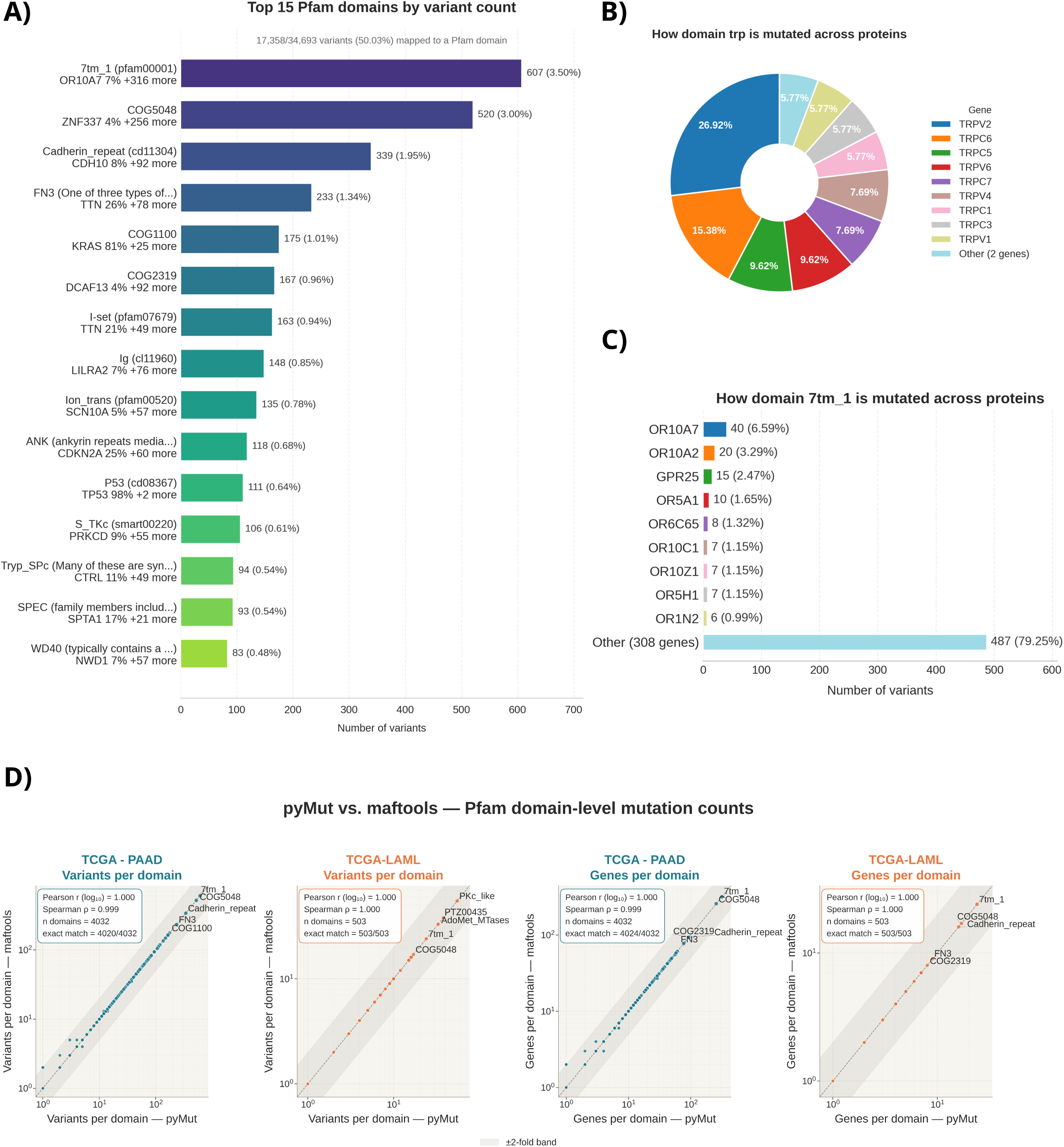
Pfam-A domain enrichment in TCGA PAAD and cross-tool concordance with Maftools. (A) Top 15 Pfam-A domains in TCGA PAAD ranked by variant count; 17,358 of 34,693 variants (50.0%) mapped to a Pfam-A domain. Bars are annotated with the largest contributing gene, its share of the domain’s variants and the number of additional contributing genes (e.g. 7tm_1, 607 variants, 3.5% of mapped variants, OR10A7 6.59% plus 316 more genes; P53 domain, 111 variants, TP53 98%; COG1100, 175 variants, KRAS 81%). (B) Distribution of the variants mapping to the transient-receptor-potential (trp) channel domain across proteins: TRPV2 26.92%; TRPC6 15.38%; TRPC5 9.62%; TRPV6 9.62%; TRPC7 7.69%; TRPV4 7.69%; TRPC1 5.77%; TRPC3 5.77%; TRPV1 5.77%; other (2 genes) 5.77%. (C) Distribution of the variants mapping to the 7tm_1 olfactory-receptor domain across proteins: OR10A7 40 (6.59%); OR10A2 20 (3.29%); GPR25 15 (2.47%); OR5A1 10 (1.65%); OR6C65 8 (1.32%); OR10C1 7 (1.15%); OR10Z1 7 (1.15%); OR5H1 7 (1.15%); OR1N2 6 (0.99%); other (308 genes) 487 (79.25%). Passenger-rich domains (B, C) disperse variants across many proteins, whereas driver domains are dominated by a single gene (A). (D) Domain-level concordance between pyMut and Maftools (log10 scale; grey band, ±2-fold): variants per domain and genes per domain in TCGA PAAD (n = 4,032 domains) and TCGA LAML (n = 503 domains). Pearson r (log10) = 1.000 in all four comparisons (Spearman ρ = 0.999-1.000); exact matches in 4,020 of 4,032 PAAD domains for variants per domain and 4,024 of 4,032 for genes per domain, and 503 of 503 LAML domains for both measures.

In summary, domain-level aggregation localizes recurrent alterations to functional regions and matches Maftools almost exactly, but raw domain rankings are dominated by gene size and passenger burden, the top domains mix genuine driver regions with long, passenger-rich domains, so domain-level views complement rather than replace gene-level frequencies.

## DISCUSSION

We asked two questions: can a Python-native toolkit reproduce Maftools reference analyses with numerical fidelity, and can it recover known cancer biology end-to-end, from raw mutation files to publication-ready figures? Our data answer both affirmatively. pyMut matched Maftools exactly on per-sample tumor mutational burden in two independent TCGA cohorts, reproduced every filtering workflow record-for-record, and recovered the established genetics of both diseases: *FLT3, DNMT3A* and *NPM1* frequencies in LAML, the *KRAS-TP53* driver hierarchy in PAAD, and the DNMT3A R882 and TP53 R175H domain hotspots. Because round-trip conversion was lossless for all 2,091 LAML and 37,619 PAAD records, this concordance reflects a data model that preserves variant content end-to-end, not a coincidence of summary statistics. We therefore conclude that a single Python toolkit can deliver the Maftools workflow without sacrificing correctness.

PyMut’s practical advantages follow directly from this design and are concrete, not aspirational. First, the unified PyMutation object ingests VCF and MAF through one schema, eliminating format conversions. Existing alternatives force users to chain tools manually: VCFtools and VIVA process VCF only and lack cohort-level cancer analytics; fuc converts files but offers no cancer-specific analysis [6,7,8]. Second, transparent Parquet caching cut load times 43- to 112-fold on VCF files and peak memory 1.6- to 4.4-fold; on our largest test file, loading fell from 174 s to 1.6 s, turning iterative exploratory analysis from a bottleneck into an interactive workflow. Third, pyMut is Python-native, unlike the R-based Maftools [2]. It builds on pandas, NumPy and scikit-learn [21,22], and its outputs feed directly into the notebook and machine-learning environments where most computational biology now runs. Fourth, annotation is integrated rather than delegated: VEP wrapping for both formats [12], Pfam-A domain mapping with an extended UniProt/DuckDB lookup [17], COSMIC Cancer Gene Census cross-referencing [27] and OncoKB actionability assessment [18] all write back into the same object, and every filter logs its criteria and retained-variant counts to the object metadata, making each transformation auditable. Together these features replace a multi-tool, multi-language pipeline with a single reproducible object.

Among Python tools, MutScape [11] is the closest comparator, and we want to be precise about the comparison. MutScape provides mutational signature analysis and polished multi-track cohort visualization, and its published examples set a useful standard for presentation. Other Python packages, such as SigProfilerExtractor [9], SigProfilerAssignment [16] and MuSiCal [10], focus specifically on mutational signature analysis rather than on the broader mutation-analysis workflow. We benchmarked pyMut against MutScape only partially, because installation problems prevented a full numerical head-to-head, so our assessment rests on inspection of MutScape’s example datasets and on visual and semantic agreement with its outputs rather than on replicated statistics. This is a real gap in our validation, and we flag it as such. That said, the architectural difference is independent of benchmarking, MutScape lacks a unified VCF/MAF data model and the integrated annotation, filter-traceability and caching layer that pyMut provides, so the two tools overlap in signatures and visualization but not in scope. A rigorous quantitative comparison on shared inputs and with matched parameters, like the one we performed for Maftools, remains necessary. We plan to complete it once we resolve installation issues on either side.

Our conclusions also carry limitations that matter, and we state them specifically rather than generically. First, the LAML signature decomposition deserves caution: one extracted signature matched SBS6 at only 0.54 cosine similarity, in both pyMut and Maftools, so mismatch-repair deficiency in that cohort is suggestive, not proven; this is an inherent limit of NMF inference at LAML’s low mutation counts (median 9 variants per sample), consistent with benchmark studies showing that all fitting tools struggle at low mutation burdens [33–35], not a defect of either implementation. Second, in PAAD the third extracted signature matched SBS52 (cos = 0.83), which COSMIC annotates as a possible sequencing artefact; we therefore report it as a computational match, and the two MMR-associated profiles (SBS6, cos = 0.90; SBS15, cos = 0.84) support but do not by themselves establish mismatch-repair deficiency in that cohort. Third, our somatic interaction analysis was underpowered: with 193 LAML samples, only three co-occurrence pairs (*RUNX1-ASXL1, IDH2-RUNX1, IDH2-ASXL1*) survived FDR correction, and the well-documented FLT3-NPM1 co-occurrence (OR = 3.79) reached nominal but not adjusted significance. This is a reminder that tool fidelity cannot substitute for cohort size. Fourth, domain-level rankings are dominated by gene length and passenger load: the 7tm_1 olfactory-receptor domain topped the PAAD ranking with 607 variants spread across 316 genes, so Pfam aggregation complements but cannot replace gene-level evidence of selection. Finally, pyMut currently reproduces the Maftools analyses rather than extending them. We excluded features such as CoMut-style multi-track plots [36] from this validation. Users who need analyses unique to the R ecosystem, such as driver-gene detection or survival modeling, must still use Maftools.

Future work follows from these limits. We will broaden external validation to additional TCGA cohorts and to a full numerical comparison with MutScape and other Python tools; add the missing visualization layer, including CoMut-style plots [36]; and extend the PyMutation model to copy-number and structural-variant data so that mutation analysis integrates with the broader genomic picture. On the analytical side, we plan to complement de novo NMF with signature refitting against the COSMIC catalog, as implemented for example in SigProfilerAssignment [16], which should give more stable assignments in low-burden cohorts such as LAML, and to scale benchmarking from exome-sized inputs to whole-genome VCFs, where the caching gains we measured should matter most.

## CONCLUSIONS

pyMut does for Python-centric cancer genomics what Maftools did for R: it delivers a validated, reproducible somatic mutation workflow in the environment where much of computational biology now runs, numerically identical where the reference defines ground truth, transparent where it diverges, and honest about its limits.

## AVAILABILITY AND REQUIREMENTS

**Project name:** pyMut Project home page: https://github.com/Molecular-Oncology-Group-UFV/PyMut **Operating system(s):** pyMut’s core Python codebase is OS-agnostic (Python ≥ 3.10), but several modules invoke external command-line bioinformatics tools (Ensembl VEP, tabix) that are only natively supported on Linux and macOS; Windows users would need WSL. **Programming language:** Python (>= 3.10) **Other requirements:** pandas v2.3.3, NumPy v1.26.4, scikit-learn v1.7.2, SciPy v1.11.4, PyArrow v14.0.2, matplotlib v3.10.9; Ensembl VEP v114 (offline annotation); public OncoKB API access for actionability assessment. **License:** MIT License.

## DECLARATIONS

### ETHICS APPROVAL AND CONSENT TO PARTICIPATE

Not applicable. This study used only publicly available, de-identified data from published cohorts (TCGA, 1000 Genomes Project) and did not involve human participants, human data requiring consent, or animals.

### CONSENT FOR PUBLICATION

Not applicable.

### AVAILABILITY OF DATA AND MATERIALS

The pyMut source code, documentation, example data and tutorial notebooks are available at https://github.com/Molecular-Oncology-Group-UFV/PyMut under the MIT License, and an archived version is available at Figshare https://doi.org/10.6084/m9.figshare.33971722. The TCGA LAML and PAAD cohorts are available through the Genomic Data Commons at https://portal.gdc.cancer.gov/projects/TCGA-LAML and https://portal.gdc.cancer.gov/projects/TCGA-PAAD; 1000 Genomes Phase 3 VCFs at https://ftp.1000genomes.ebi.ac.uk/vol1/ftp/release/20130502/; Ensembl reference genomes and the VEP v114 cache at https://ftp.ensembl.org/pub/release-114/; COSMIC v102 and the SBS96 v3.4 signature set at https://cancer.sanger.ac.uk/cosmic (registration and academic license required); Pfam-A domain annotations at https://ftp.ebi.ac.uk/pub/databases/Pfam/current_release/ (Pfam-A.regions.tsv.gz and Pfam-A.clans.tsv.gz); and Human Protein Atlas data at https://www.proteinatlas.org/about/download.

### AUTHORS’ CONTRIBUTIONS

A.L.U.G. and J.C.B. contributed equally to this work (software development, analysis, writing). S.G.M. and A.L.M. contributed to software development. J.Á.B. and V.J.S.A.L. conceived and supervised the study and reviewed the manuscript. V.J.S.A.L. acquired funding. All authors read and approved the final manuscript.

## ACKNOWLEDGEMENTS

The authors express gratitude to Dr. Jose Luis Rodriguez Peralto and Dr. Maite Iglesias Badiola, for their unwavering support to the group.

## SUPPLEMENTARY FIGURES

**Figure S1.**
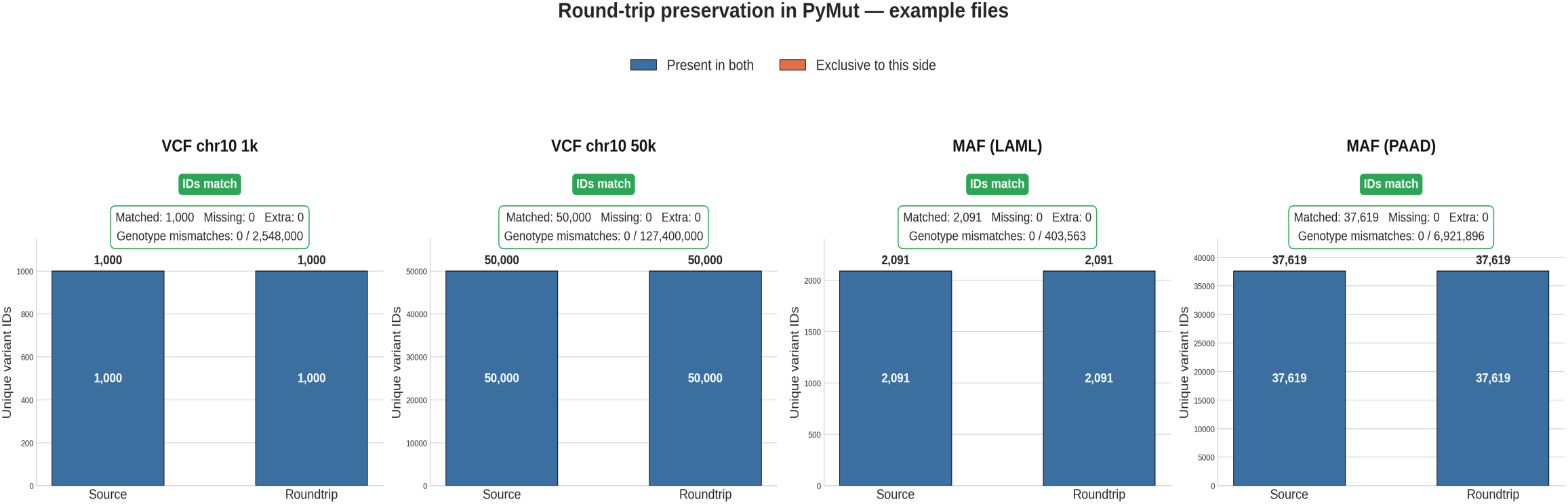
Round-trip conversion through the PyMutation object is lossless. VCF→PyMutation→VCF and MAF→PyMutation→MAF round-trip tests on four files (source vs round-trip bars; blue, variant IDs present in both; orange, exclusive to one side). Left to right: 1,000-variant VCF (chr10) — 1,000 matched IDs, 0 missing, 0 extra, 0 genotype mismatches out of 2,548,000 compared genotypes; 50,000-variant VCF (chr10) — 50,000 matched IDs, 0 missing, 0 extra, 0 mismatches out of 127,400,000; TCGA LAML MAF — 2,091 matched records, 0 missing, 0 extra, 0 mismatches out of 403,563; TCGA PAAD MAF — 37,619 matched records, 0 missing, 0 extra, 0 mismatches out of 6,921,896.

**Figure S2.**
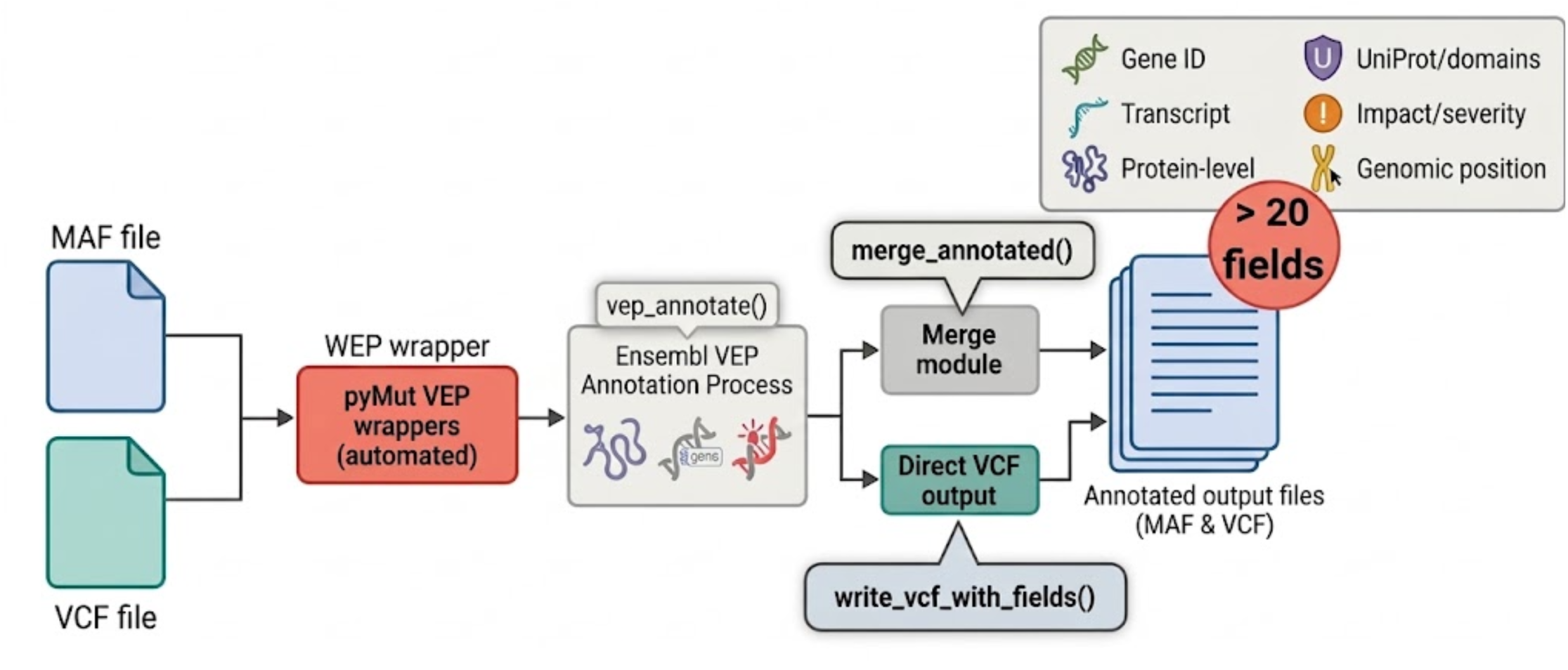
Automated VEP annotation workflow in pyMut. MAF and VCF input files are processed by the automated pyMut VEP wrappers (for MAF inputs, genomic region keys are constructed from chromosome, start and end coordinates, reference allele, and alternate allele; the diagram shows the shared wrapper for both formats). Ensembl VEP annotation (vep_annotate()) is followed by two routes: the merge module (merge_annotated()), which reintegrates annotations into the variant table, and direct VCF output (write_vcf_with_fields()), which encodes annotations in a dedicated INFO subfield. Annotated output files (MAF and VCF) gain more than 20 fields per variant, including gene ID, transcript, protein-level effects, UniProt/domains, impact/severity and genomic position. VEP, Variant Effect Predictor.

**Figure S3.**
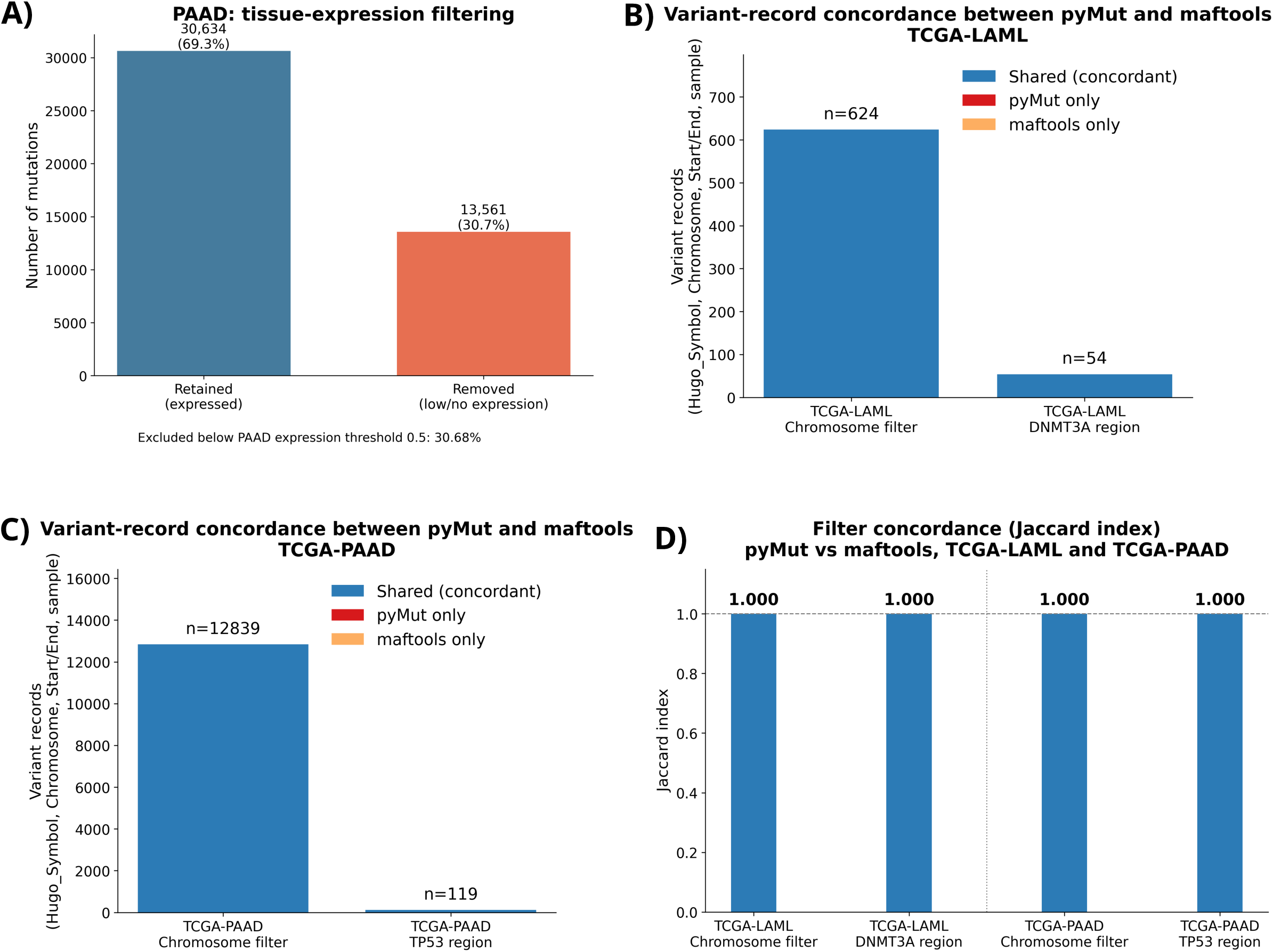
Tissue-expression filtering in TCGA PAAD and record-level concordance of pyMut and Maftools filters. (A) Tissue-expression filter in TCGA PAAD (Human Protein Atlas RNA consensus data; PAAD expression threshold 0.5, retaining genes with medium or high pancreatic expression): 30,634 mutations retained (69.3%) in expressed genes and 13,561 removed in genes with low or no pancreatic expression. (B) Variant-record concordance between pyMut and Maftools in TCGA LAML (records matched by Hugo_Symbol, chromosome, start/end and sample): chromosome filter (chromosomes 1, 2, 3 and 17), n = 624 records; DNMT3A region filter (chr2:25,455,845-25,565,459), n = 54 records. All records are shared (blue); no pyMut-only (red) or Maftools-only (orange) records. (C) Same comparison in TCGA PAAD: chromosome filter, n = 12,839 records; TP53 region filter (chr17:7,571,720-7,590,868), n = 119 records; all records shared. (D) Filter concordance measured by the Jaccard index for the four filters in (B) and (C): 1.000 in all cases.

## SUPPLEMENTARY TABLES

**Table S1. Somatic interactions among the top 25 mutated genes in TCGA LAML.** Pairwise co-occurrence and mutual exclusivity analysis of the 300 gene pairs in the TCGA acute myeloid leukemia cohort (193 tumor samples). For each pair: number of altered samples per gene, number of samples with both genes altered, only gene 1 altered, only gene 2 altered, or neither altered; odds ratio (OR), nominal p-value (Fisher’s exact test), and p-value adjusted by false discovery rate (FDR). Significant pairs (FDR < 0.05): *RUNX1–ASXL1* (OR = 58.67), *IDH2–RUNX1* (OR = 9.81) and *IDH2–ASXL1* (OR = 43.00), all co-occurrences.

## LIST OF ABBREVIATIONS

COSMIC: Catalogue of Somatic Mutations in Cancer
FDR: false discovery rate
LAML: acute myeloid leukemia (TCGA)
MAF: Mutation Annotation Format
MMR: mismatch repair
NGS: next-generation sequencing
NMF: non-negative matrix factorization
OR: odds ratio
PAAD: pancreatic adenocarcinoma
SNV: single-nucleotide variant
TCGA: The Cancer Genome Atlas
TMB: tumor mutational burden
VCF: Variant Call Format
VEP: Variant Effect Predictor

